# i-Motif versus Hairpin: The Fold of C9orf72 Antisense Repeat DNA Decides the Material State of Its Assemblies with Poly-L-lysine

**DOI:** 10.64898/2026.12.23.776584

**Authors:** Susmita Pradhan, Arun Pratap Singh, Shubhangi Sharma, Satyajit Patra

## Abstract

The repeat expansion in C9orf72, the most common genetic cause of amyotrophic lateral sclerosis (ALS) and frontotemporal dementia (FTD), carries (G_4_C_2_)_n_ repeats on one strand and (C_4_G_2_)_n_ repeats on the complementary strand. The (C_4_G_2_)_n_ strand folds into an i-motif or hairpin, but whether its fold decides the material state of its assemblies is unknown. We show that (C_4_G_2_)_4_ forms solid-like aggregates or liquid droplets with poly-L-lysine (PLL), depending on its fold. FRET and circular dichroism show that pH switches the strand between an i-motif (pH 3), a hairpin-like fold (pH 4–10) and an extended strand (pH ≥ 11), and these folds persist with PLL. Fusion analysis shows the i-motif forms non-fusing aggregates, whereas the hairpin-like fold forms liquid droplets. Thus the type of fold, not folding itself, decides the material state, and i-motif formation switches assemblies from liquid-like to solid-like, highlighting the i-motif as a potential therapeutic target in C9orf72-related ALS/FTD.

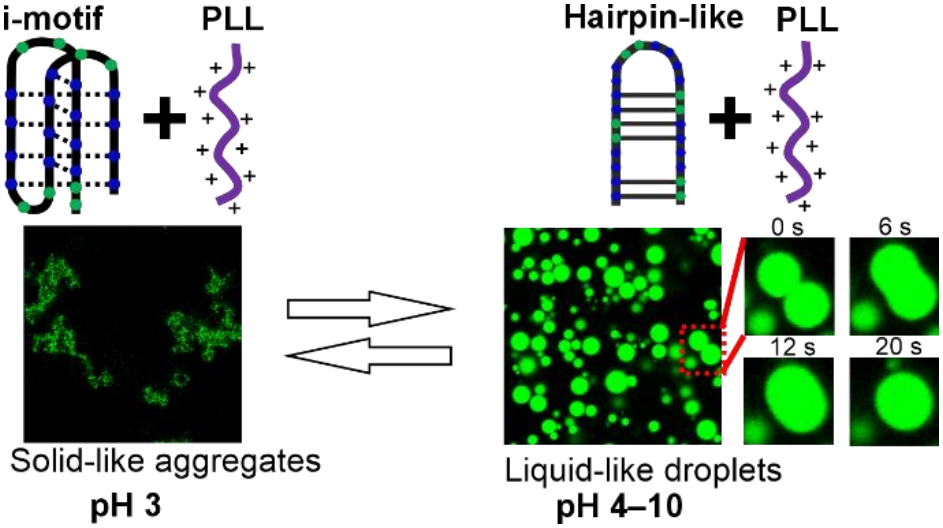

## 1. Introduction

Liquid–liquid phase separation (LLPS) of proteins and nucleic acids leads to the formation of membraneless organelles, known as biomolecular condensates, which compartmentalize the intracellular space and spatiotemporally regulate subcellular organization and reactions.^1–4^ Examples include stress granules, Cajal bodies, nucleoli and P-bodies, among others.^1^ These condensates play important roles in gene regulation, RNA metabolism, signaling and the cellular stress response.^2^ Aberrant transitions of these condensates from liquid to gel-like or solid-like assemblies are involved in fatal neurodegenerative diseases, including amyotrophic lateral sclerosis (ALS) and frontotemporal dementia (FTD).^5–7^ A GGGGCC (G_4_C_2_) hexanucleotide repeat expansion in the first intron of the chromosome 9 open reading frame 72 (C9orf72) gene is the most common genetic cause of ALS and FTD.^8–10^ Healthy individuals carry fewer than about 30 repeats, whereas patients carry hundreds to thousands.^8^ Most studies have focused on the sense (G_4_C_2_)_n_ repeat,^11–13^ but bidirectional transcription also produces antisense (C_4_G_2_)_n_ transcripts, which form nuclear foci and give rise to dipeptide repeat proteins in patient tissues.^14,15^ The repeats also act at the DNA level. When the two DNA strands separate during transcription, the repeats fold into non-canonical structures, and this structural polymorphism at both the DNA and RNA levels has been proposed to initiate the molecular events that lead to disease.^16^ The cytosine-rich antisense DNA strand, d(C_4_G_2_)_n_, forms i-motifs and protonated hairpins, which have been suggested as potential drug targets.^17^ How these structures affect the assembly of the antisense repeat, and the material state of its assemblies, is not known.

Studies on other nucleic acids show that their structure strongly influences whether they form liquid or solid-like assemblies, but no general rule has emerged. Shakya and King showed that single-stranded DNA forms liquid droplets with poly-L-lysine (PLL), whereas double-stranded DNA form precipitates immediately upon mixing with PLL.^18^ They further showed that the local flexibility of DNA, and not simply its charge density, decides this behavior. Among single strands of equal charge, the more flexible poly(dT) formed droplets more readily than poly(dA), and poly(dC) precipitated, which they attributed to i-motif formation although the structure was not measured.^18^ Non-canonical structures show a similar behavior. An RNA G-quadruplex derived from the c-MYC promoter sequence forms solid-like precipitates with PLL, whereas its unstructured mutants form liquid droplets.^19^ Likewise, folded DNA i-motifs of the c-MYC promoter and the human telomere suppress droplet formation with PLL.^20^ In contrast, the c-MYC DNA G-quadruplex and the human telomeric DNA i-motif form liquid droplets with histone protein H1.^21^ Shil et al. showed that the c-MYC DNA G-quadruplex forms liquid droplets with an arginine-rich RGG peptide derived from FMRP, but not after all its arginines are replaced by lysines, even though the mutated peptide still binds the G-quadruplex.^22^ They concluded that electrostatic attraction alone is not sufficient for phase separation, and that specific interactions of arginine with the G-quadruplex, such as hydrogen bonding and cation–π interactions, are also required. For the C9orf72 repeats themselves, Raguseo et al. showed that, without any protein or peptide, the sense repeat DNA (GGGGCC)_6_ forms gel- or solid-like condensates held together by G-quadruplexes formed between several strands, whereas the antisense repeat DNA of the same length, (CCCCGG)_6_, which cannot form G-quadruplexes, does not condense.^11^ Tsuruta et al. further showed that cytosine methylation of the sense repeat DNA d(GGGGCC)_4_ shifts its G-quadruplex from a parallel towards an antiparallel topology and suppresses its phase separation with the same RGG peptide, although the droplets that still form are as fluid as those of the unmethylated DNA.^13^ Thus, the same type of fold can promote or suppress condensation, and can give liquid or solid-like assemblies, depending on the partner and the sequence, so folding by itself does not predict the material state. Moreover, most of these studies compare a folded strand with an unfolded, mutated or chemically modified one, so the effect of the fold cannot be separated from that of the sequence. Whether two different folds of the same strand give different material states is therefore not known.

The C9orf72 antisense repeat offers a way to answer this question, because its fold can be changed with pH alone, without changing the sequence. Under acidic conditions, the cytosines form hemiprotonated C·C^+^ pairs and the strand folds into an i-motif,^23–25^ whereas at higher pH it adopts a hairpin-like structure held together by G·C pairs.^17^ In this work, we use pH to switch (C_4_G_2_)_4_ between three folds and follow its assembly with PLL, a model cationic polypeptide that has been widely used to study nucleic acid phase separation.^18,20,26^ We identify the folds by FRET and circular dichroism (CD), image the assemblies by confocal microscopy, and quantify the liquid character of the droplets from their fusion dynamics. Because a fold identified in dilute solution may change in the dense phase, we then show by FRET and CD that the same folds persist in the presence of PLL. We find that the i-motif forms solid-like aggregates, whereas the hairpin-like fold forms liquid droplets. Thus, the type of fold, not folding itself, decides the material state of these repeat assemblies.

## 2. Results and discussion

### 2.1. pH-Dependent Folds of (C_4_G_2_)_4_ in Buffer

We first followed how the conformation of (C_4_G_2_)_4_ changes with pH using a FRET construct carrying Cy3 at the 5′ end and the quencher BHQ2 at the 3′ end. When the strand is compact, the two ends are close and Cy3 emission is quenched. When the strand extends, the ends move apart and the emission increases. The Cy3 emission spectra are shown in **Figure 1A**, and the emission intensity at 562 nm is plotted against pH in **Figure 1B**. The intensity increased only modestly from pH 3 to 10 and then rose sharply above pH 10. We fitted these data to a two-step sigmoidal model (**eq 1, experimental section**), which gave midpoints at pH 6.0 ± 0.5 and 10.98 ± 0.02. The first step accounted for only about 13% of the total intensity change. To confirm that these changes do not arise from the pH sensitivity of Cy3 itself, we measured the complementary sense strand, 5′-Cy3-(G_4_C_2_)_4_, without a quencher (**Figure S1**). This strand has the same length and dye position, is also composed only of G and C, but cannot form the folds of the antisense strand. Its emission was nearly constant between pH 4 and 10 and changed only at the extremes, in the direction opposite to that of the FRET construct. The two-step increase of the FRET construct therefore reflects changes in the conformation of the strand. Below pH 10 the ends remain close, so the strand is compact, and above pH 11 it extends. The small step near pH 6 suggests that the compact strand changes between two different forms, but FRET cannot tell what these forms are, because both keep the two ends close.

**Figure 1:**
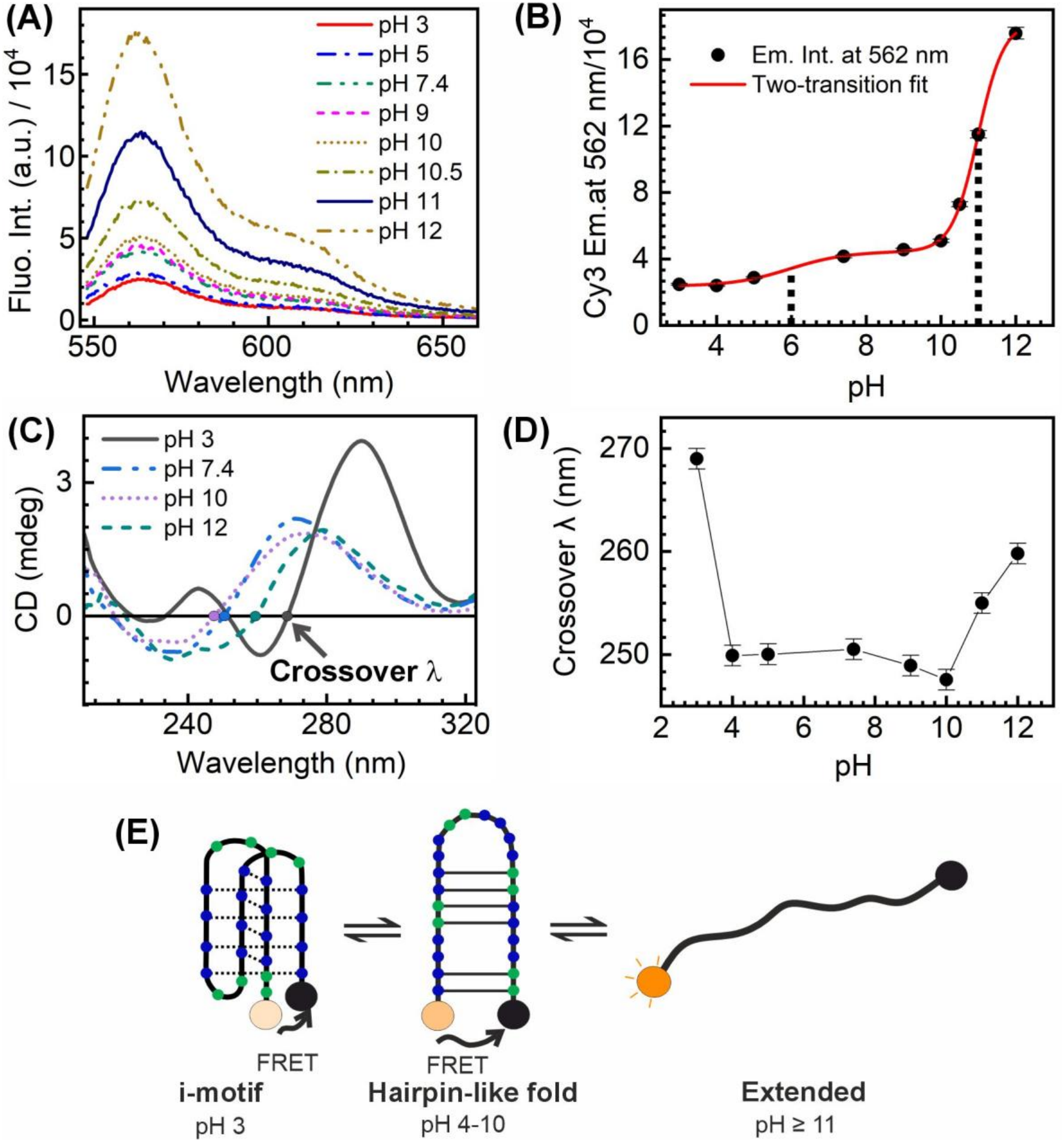
pH switches (C_4_G_2_)_4_ between three distinct folds. (A) Fluorescence emission spectra of 5′-Cy3-(C_4_G_2_)_4_-BHQ2-3′ (1 µM) at different pH values (λ_ex_ = 532 nm). (B) Cy3 emission intensity at 562 nm as a function of pH, obtained from the spectra in (A). The red line is a fit to a two-transition model, with midpoints at pH 6.0 ± 0.5 and 10.98 ± 0.02. (C) CD spectra of (C_4_G_2_)_4_ (20 µM) at pH 3, 7.4, 10 and 12. Filled circles mark the crossover wavelength (λ), defined as the zero crossing between the main negative and positive bands. (D) λ as a function of pH, obtained from the CD spectra as in (C). (E) Proposed folds of (C_4_G_2_)_4_: i-motif at pH 3, hairpin-like fold at pH 4–10, and extended strand at pH ≥ 11. Blue and green circles represent cytosine and guanine, respectively. Dotted lines indicate C·C^+^ pairs and solid lines indicate G·C pairs. All measurements were performed in 10 mM Tris and 100 mM KCl at 25°C. Error bars represent the standard deviation of three independent measurements.

To identify these forms, we recorded CD spectra of (C_4_G_2_)_4_ as a function of pH. Representative spectra are shown in **Figure 1C**, and the full set from pH 3 to 12 is shown in **Figure S2** (black lines). The spectra changed in two distinct stages. At pH 3, the spectrum showed a positive band at 290 nm and a negative band at 261 nm, with a crossover wavelength (λ) of 269 nm, characteristic of an i-motif held together by hemiprotonated C·C^+^ pairs.^27^ Between pH 3 and 5, both bands shifted to shorter wavelengths. The positive band moved from 290 to 285 nm at pH 4 and to 272 nm at pH 5. The negative band at 261 nm disappeared, and a broad negative band appeared between about 220 and 250 nm. As a result, λ dropped from 269 to 250 nm (**Figure 1D**). From pH 5 to 10, the spectra changed little. The positive band remained at 270–272 nm, the broad negative band remained between about 220 and 250 nm, and λ remained at ∼250 nm. Similar CD features, a positive band between 260 and 280 nm and a negative band near 245 nm, have been reported for base-paired B-form DNA, including G·C DNA.^28,29^ These spectra therefore indicate that the strand is held together by G·C base pairs,^17,28^ which is consistent with the hairpin reported for this repeat.^17^ At pH 4 and 5, the spectra still retained some intensity near 290 nm, which suggests that a few C·C^+^ pairs persist. Their loss near pH 6 explains the small FRET step at this pH. Above pH 10, the spectra changed again. At pH 11 and 12, the positive band became narrower on its short-wavelength side, and its maximum appeared at about 275 nm. The negative band also broadened and extended to about 255 nm. As a result, λ moved to longer wavelengths, from 248 nm at pH 10 to 255 nm at pH 11 and 260 nm at pH 12 (**Figure 1D**). This change is consistent with the loss of G·C pairs when guanine N1 deprotonates (pKa ≈ 9.3),^30^ and it explains the sharp increase in FRET above pH 10. FRET and CD together therefore show three folds (**Figure 1E**): an i-motif at pH 3, a compact, hairpin-like fold at pH 4–10, and an extended strand at pH ≥ 11.

### 2.2. Assemblies of (C_4_G_2_)_4_ with PLL and Their Material State

To test whether these folds lead to different assemblies, we mixed (C_4_G_2_)_4_ (20 µM, 5% FAM-labeled) with PLL (1.4 µM) and imaged the samples by confocal fluorescence and DIC microscopy (**Figure 2A**). The type of assembly followed the fold. At pH 3, where the strand forms an i-motif, irregular aggregates formed. At pH 4–9, where it adopts the hairpin-like fold, round droplets formed (**Figure 2A** and **Figure S3**). At pH 12, no assembly was seen. The DIC images showed the same structures as the fluorescence images, so the assemblies are not caused by the label. The turbidity was high at pH 3–9 and dropped close to zero at pH 12 (**Figure 2B**). At pH 3–9, the high turbidity shows that the mixture separates into a dilute phase and a dense phase of droplets or aggregates. At pH 12, the near-zero turbidity shows that the solution remains a single homogeneous phase. Thus, a dense phase forms at both pH 3 and pH 4–9, but its nature differs: aggregates form only at pH 3. We therefore checked whether this switch could be caused by a change in PLL, or by the low pH acting on any DNA, rather than by the DNA fold. First, the lysine side chains of PLL have an apparent pKa of about 10,^31^ so PLL stays largely charged between pH 3 and 9, and its random-coil CD spectrum does not change over this range (**Figure S4**). PLL therefore remains the same across this pH range and cannot account for the switch. Second, the unstructured strand dT_22_ formed round droplets with PLL at pH 3 (**Figure 2C**), so low pH does not make every DNA aggregate. The aggregates at pH 3 therefore come from the i-motif fold of (C_4_G_2_)_4_. At pH 12, in contrast, PLL is largely uncharged and becomes α-helical (**Figure S4**).^32^ This loss of charge removes most of the electrostatic attraction between PLL and the DNA, which is the most likely reason that no assembly forms at this pH.

**Figure 2:**
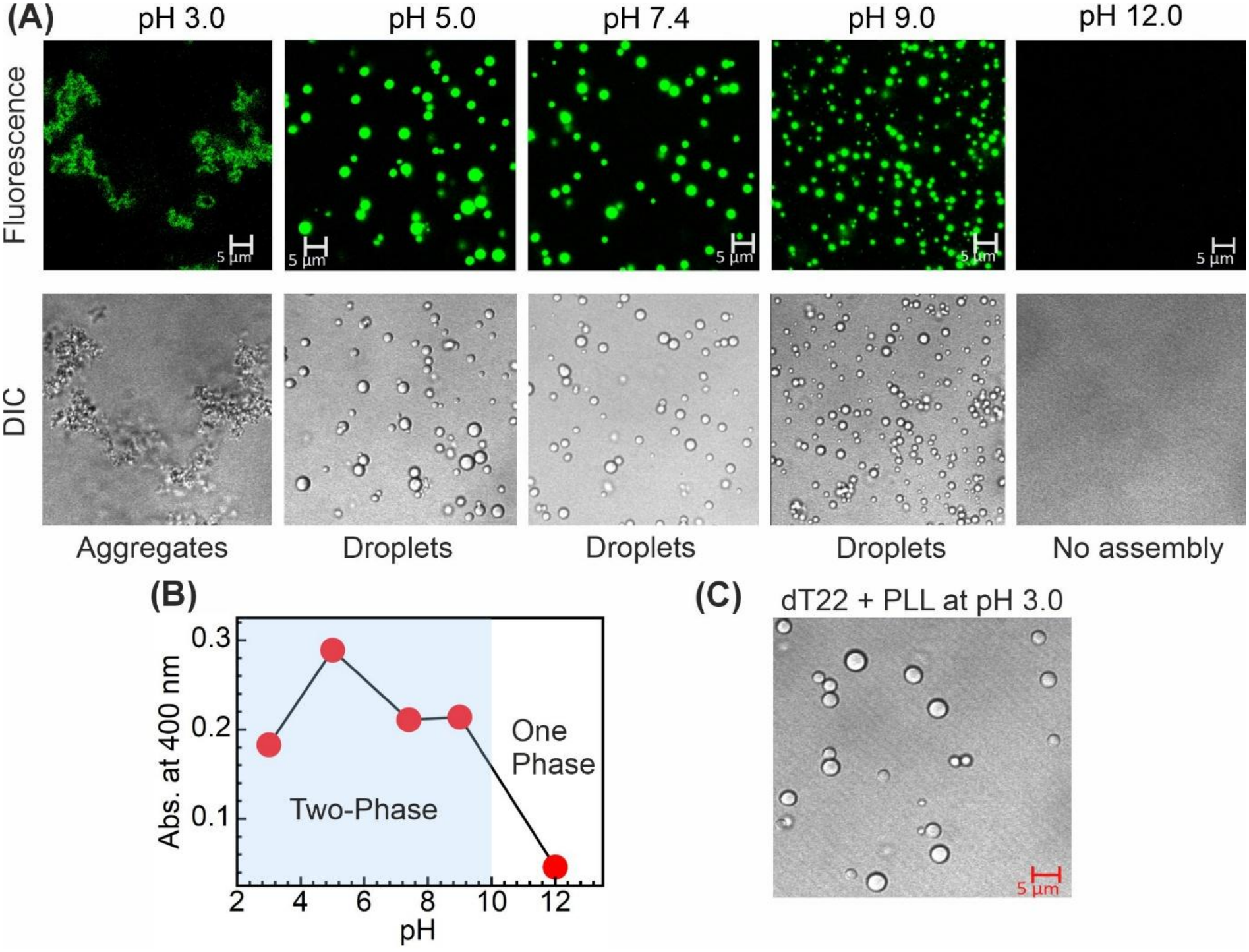
The fold of (C_4_G_2_)_4_ decides the type of assembly formed with PLL. (A) Confocal fluorescence (top) and DIC (bottom) images of (C_4_G_2_)_4_ (20 µM, 5% FAM-labeled) with PLL (1.4 µM) at pH 3.0, 5.0, 7.4, 9.0 and 12.0. Irregular aggregates form at pH 3.0, spherical droplets form at pH 5.0– 9.0, and no assembly is observed at pH 12.0. All fluorescence images were recorded with identical settings. (B) Turbidity (OD_400_) of the same samples as a function of pH. (C) DIC image of dT22 (20 µM) with PLL (1.4 µM) at pH 3.0, showing droplets under identical conditions. All samples contained 10 mM Tris and 100 mM KCl. Scale bars: 5 µm.

A round shape alone does not show that a droplet is liquid, so we followed droplet fusion by time-lapse confocal imaging (**Figure 3**). For the fusion measurements at pH 5 and 9, we used a 5-fold higher concentration at the same DNA:PLL ratio (100 µM DNA and 7.1 µM PLL). This gave more and larger droplets, and therefore more fusion events suitable for analysis. At both pH values, two droplets in contact formed a neck and relaxed into a single sphere within seconds (**Figure 3A,B**). The final droplet size agreed within a few percent with that expected from volume conservation, which confirms complete coalescence. The length L of the fusing pair decreased with time and was well described by a compressed exponential (**Figure 3A,B**, right). The exponent β varied between 1.0 and 2.8 among events (**Figures 3, S5 and S6**), mainly because the initial neck growth was resolved to different extents at different frame intervals. We therefore used the fusion time τ, which was well defined in all fits, for further analysis. For the events shown in Figure 3, the initial diameters of the two droplets were 4.1 and 3.7 µm at pH 5 and 5.9 and 6.6 µm at pH 9, and τ was 7.0 ± 0.2 s and 11.5 ± 0.2 s, respectively. Because τ increases with droplet size, these single values cannot be compared directly, and we therefore analyzed τ as a function of droplet size.

**Figure 3:**
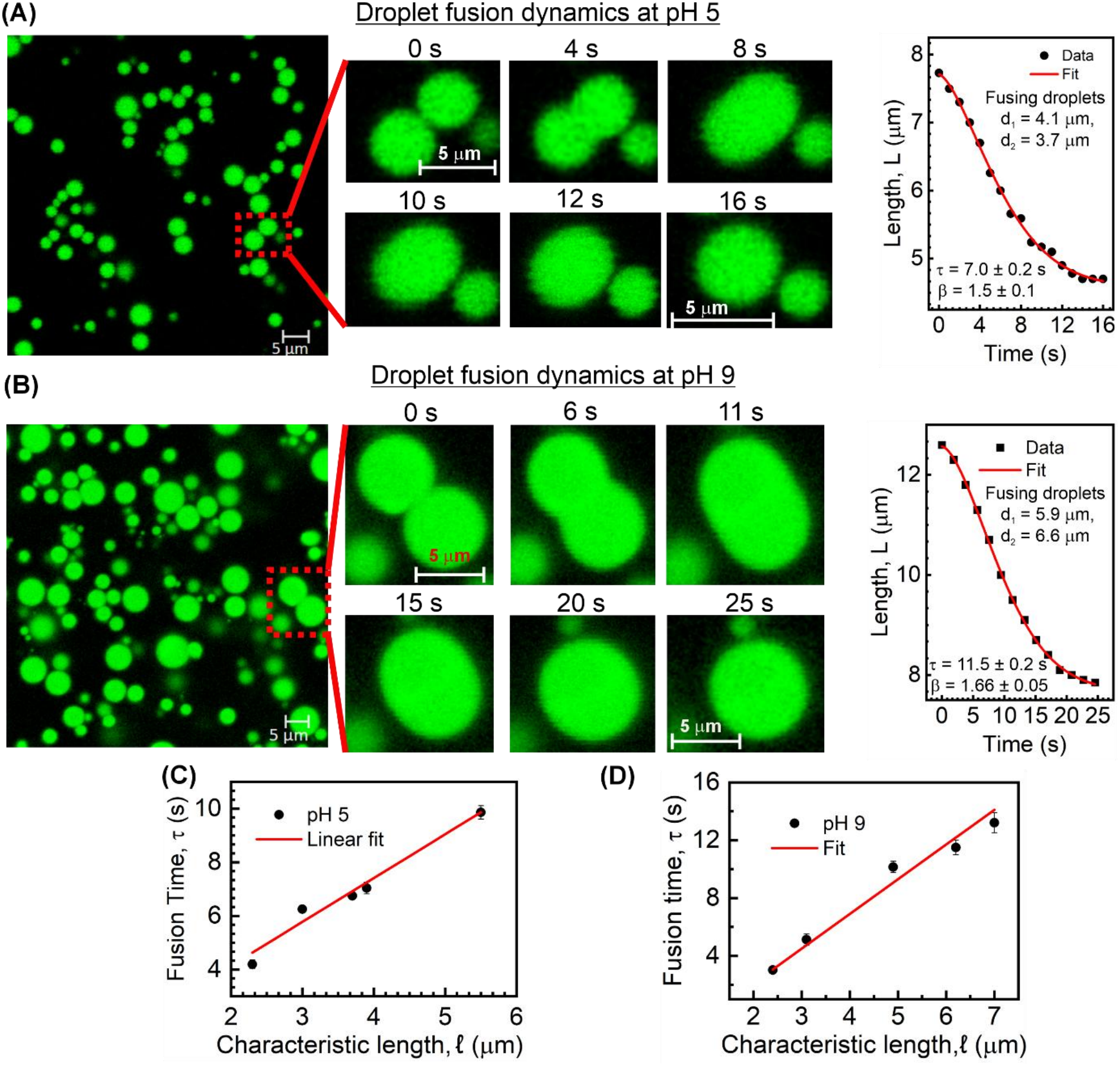
(C_4_G_2_)_4_–PLL droplets at pH 5 and pH 9 are liquid-like and fuse within seconds. (A) Fusion of two droplets at pH 5. Left: confocal fluorescence image at t = 0; the red box marks the fusing pair. Middle: time-lapse images of the boxed region. Right: length L of the fusing doublet as a function of time, with a fit to a compressed exponential, *L*(*t*) = *L*_∞_ + (*L*_0_ − *L*_∞_) *exp*[−(*t*/*τ*)^*β*^], where τ is the fusion time and β ≥ 1 reflects the initial neck-formation stage. (B) The same at pH 9. (C, D) Fusion time τ as a function of the characteristic length *l* = (*d*_1_*d*_2_)^1/2^, where *d*_1_ and *d*_2_ are the diameters of the two fusing droplets, at pH 5 (C) and pH 9 (D), from n = 5 events each. The red lines are linear fits, and the slopes give the inverse capillary velocity η/γ = 1.6 ± 0.1 s µm^−1^ at pH 5 and 2.4 ± 0.2 s µm^−1^ at pH 9. Samples contained 100 µM (C_4_G_2_)_4_ (1 % FAM-labeled) and 7.1 µM PLL in 10 mM Tris and 100 mM KCl. Time t = 0 is the last frame before the doublet length begins to decrease. Scale bars: 5 µm.

For highly viscous droplets such as biomolecular condensates, the fusion time scales with droplet size as τ ≈ (η/γ)*l*, where η is the viscosity, γ is the surface tension and *l* is the characteristic length of the fusing pair.^33,34^ At both pH values, τ increased linearly with *l* (**Figure 3C,D**; further events in **Figures S5** and **S6**). The slopes give inverse capillary velocities η/γ of 1.6 ± 0.1 s µm^−1^ at pH 5 and 2.4 ± 0.2 s µm^−1^ at pH 9, within the range reported for liquid-like biomolecular condensates.^33,35,36^ The aggregates formed at pH 3, which were already abundant at the concentration used in **Figure 2**, neither fused nor changed shape over 120 s (**Figure S7**). The hairpin-like fold therefore forms liquid droplets with PLL, whereas the i-motif forms solid-like aggregates.

### 2.3. Folds of (C_4_G_2_)_4_ in the Presence of PLL

The results so far link each fold of (C_4_G_2_)_4_ to a distinct material state: solid-like aggregates at pH 3 and liquid droplets at pH 5 and 9 (**Figures 2 and 3**). However, the folds were identified in dilute buffer (**Figure 1**), whereas the assemblies form in the presence of PLL. Binding to a polycation could change the fold, so it remains to show that the same folds are present under the conditions where the assemblies form. We therefore recorded FRET and CD spectra of (C_4_G_2_)_4_ with PLL under the conditions used for imaging in Figure 2 (**Figure 4**). These measurements include both the dense and the dilute phase. Because the DNA is strongly enriched in the assemblies (**Figure 2A**), a large part of the signal is expected to come from them. With PLL, Cy3 emission was lowest at pH 3, remained low between pH 5 and 11, and increased about 5-fold at pH 12 (**Figure 4A,B**). The strand therefore stays compact up to pH 11 and extends only at pH 12. The CD spectra showed the same three states as in buffer (**Figure 4C, Full set in Figure S2, supporting information**). At pH 3, the spectrum had the i-motif signature, with a crossover at 272 nm. Between pH 4 and 11, the crossover stayed at 251–252 nm, close to that of the hairpin-like fold in buffer (**Figure 4D, Figure 1D**). At pH 12, the crossover moved to 261 nm, and a negative band near 220 nm appeared from α-helical PLL (**Figure S4**). The folds identified in buffer therefore persist in the presence of PLL. The switch from the i-motif to the hairpin-like fold occurs between pH 3 and 4 under both conditions, and this is exactly where the assemblies change from irregular aggregates to round droplets (**Figure 2A, Figure S3**). With PLL, the hairpin-like fold is stable up to pH 11, one unit higher than in buffer, and the strand extends only at pH 12, where PLL loses its charge and no assembly forms. The material state of the assemblies therefore follows the fold of the DNA: the i-motif forms solid-like aggregates, whereas the hairpin-like fold forms liquid droplets (**Figure 4E**).

**Figure 4:**
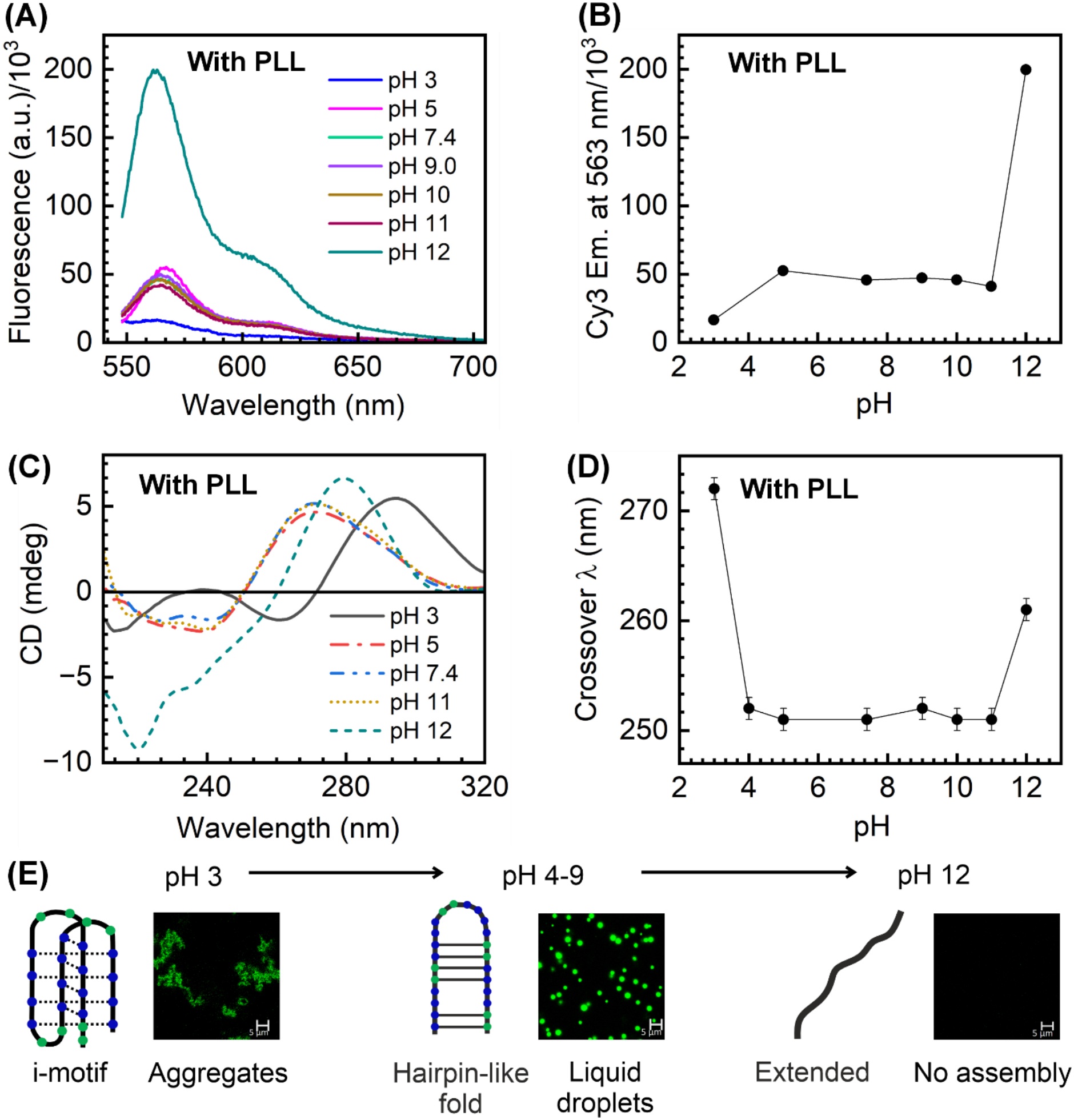
The folds of (C_4_G_2_)_4_ persist under phase-separating conditions. (A) Fluorescence emission spectra of Cy3-(C_4_G_2_)_4_-BHQ2 with PLL at different pH values. (B) Cy3 emission at 563 nm as a function of pH, obtained from the spectra in (A). (C) CD spectra of (C_4_G_2_)_4_ with PLL at selected pH values. The negative band near 220 nm at pH 12 arises from α-helical PLL. (D) CD crossover wavelength as a function of pH, obtained from the CD spectra (**full set in Figure S2**). Error bars represent the standard deviation of 3-independent measurements. (E) Scheme relating the fold of (C_4_G_2_)_4_ to the material state of its assemblies with PLL; the fluorescence images are taken from Figure 2A (scale bar, 5 µm). For the fluorescence measurements, samples contained 20 µM (C_4_G_2_)_4_ (including 1 µM Cy3/BHQ2-labeled strand) and 1.4 µM PLL; for the CD measurements, samples contained 20 µM unlabeled (C_4_G_2_)_4_ and 1.4 µM PLL. All samples were in 10 mM Tris and 100 mM KCl, and measurements were made on the whole phase-separated sample (dense and dilute phases together).

### 2.4. Why the Fold Decides the Material State?

To understand why the fold decides the material state, we first identified the interactions that hold the assemblies together. (C_4_G_2_)_4_ alone formed no assemblies at pH 3, so the i-motif aggregates require PLL and do not arise from direct DNA–DNA association (**Figure S8**). With the hairpin-like fold at pH 7.4, only a few small droplets formed without added KCl, round droplets formed between 50 and 500 mM KCl, and no assemblies formed in 1000 mM KCl, which screens the phosphate–lysine ion pairs (**Figure S9**). A similar salt window has been reported for PLL with single-stranded DNA.^18,37^ In contrast, 20 wt% 1,6-hexanediol, which disrupts hydrophobic contacts,^38–40^ did not prevent droplet formation at pH 7.4 (**Figure S10**). The assemblies are therefore held together by electrostatic contacts between DNA and PLL.

Both folds therefore bind PLL through the same electrostatic contacts, yet the i-motif forms solid-like aggregates and the hairpin-like fold forms liquid droplets. PLL cannot account for this difference, because it remains largely charged from pH 3 to 9, across both the aggregate and the droplet regime. The difference must therefore come from the DNA. Shakya and King showed that the local flexibility of DNA, and not simply its charge density, decides whether DNA forms liquid droplets or precipitates with PLL.^18^ Among single strands of equal charge density, poly(dA), which is stiffer than poly(dT) because its bases stack, formed fewer droplets than poly(dT). Single-stranded poly(dC) precipitated with PLL and formed droplets only when the solutions were mixed above its melting temperature, which the authors attributed to i-motif formation, although the structure was not measured.^18^ Double-stranded DNA, which is much stiffer, also precipitated with PLL and formed droplets only at about 0.8–1 M NaCl,^18,37^ and adding a complementary strand to single-stranded DNA droplets made them gel-like.^18^ The reason is that a liquid requires the contacts between DNA and PLL to break and re-form quickly, so that molecules can rearrange and droplets can fuse. A flexible strand can release its contacts one at a time. A rigid, compact fold must release many contacts together, so its contacts become effectively permanent, and the assembly grows by molecules sticking where they land, which gives the irregular shape of the aggregates. The two folds of (C_4_G_2_)_4_ differ in exactly this respect. In the i-motif, all 16 cytosines are paired in a compact four-stranded structure. The hairpin-like fold can form at most eight G·C pairs, because the strand has only eight guanines, and it leaves at least eight cytosines unpaired and flexible. With the fold measured in the presence of PLL (**Figure 4**), our results provide direct structural support for the proposal that i-motif formation causes precipitation with PLL:^18^ the rigid i-motif forms solid-like aggregates, and the more flexible hairpin-like fold of the same strand forms liquid droplets. A similar arrest has been reported for an RNA G-quadruplex, which mediates strong pairwise interactions with PLL that arrest phase separation and give solid-like condensates.^19^

These results differ from those reported for i-motifs of oncogene promoter and telomeric sequences with PLL, where the folded i-motif suppressed droplet formation and droplets became more fluid as the strand unfolded.^20^ For the C9orf72 antisense repeat, the i-motif forms solid-like aggregates, and the liquid droplets come not from an unfolded strand but from a second folded state, the hairpin-like fold, which is possible because the guanines of (C_4_G_2_)_4_ can pair with its cytosines. The partner also matters: i-motifs form liquid droplets with histone H1,^21^ whose disordered tails may supply the flexibility that a rigid fold lacks.

## 3. Conclusions

We have shown that pH switches the C9orf72 antisense repeat (C_4_G_2_)_4_ between an i-motif, a hairpin-like fold and an extended strand, and that these folds persist in the presence of PLL. With PLL, the i-motif forms solid-like aggregates that do not fuse, whereas the hairpin-like fold forms liquid droplets that fuse within seconds. Both assemblies are held together by the same electrostatic contacts between DNA and PLL, and both come from folded forms of the same strand. The material state is therefore decided by the type of fold, not by folding itself, and a change of one pH unit is enough to convert liquid droplets into solid-like aggregates without any change in sequence. The rigid, fully paired i-motif forms contacts with PLL that cannot rearrange, whereas the partly unpaired, more flexible hairpin-like fold keeps its contacts dynamic. i-Motifs form in human cells,^41^ and the C-rich antisense strand is part of the C9orf72 repeat expansion. Our findings therefore show that i-motif formation can switch C9orf72 repeat assemblies from a liquid-like to a solid-like state, highlighting the i-motif as a potential therapeutic target in C9orf72-related ALS/FTD.

## 4. Experimental Section

### 4.1. Materials

Unlabeled (C_4_G_2_)_4_ (5′-CCCCGGCCCCGGCCCCGGCCCCGG-3′) and dT22 were purchased in desalted form, and 5′-FAM-labeled (C_4_G_2_)_4_, 5′-TAMRA-labeled (C_4_G_2_)_4_, the FRET construct 5′-Cy3-(C_4_G_2_)_4_-BHQ2-3′ and 5′-Cy3-labeled (G_4_C_2_)_4_ were purchased with HPLC purification, all from Bioserve Biotechnologies (Hyderabad, India). All oligonucleotides were used without further purification. Stock solutions were prepared in TE buffer (10 mM Tris, 0.1 mM EDTA, pH 8.0), divided into small aliquots and stored at −20 °C. Poly-L-lysine hydrobromide (PLL, MW 30-70 KDa), Tris(hydroxymethyl)-aminomethane (Tris, ≥ 99.9%), KCl (ACS reagent, ≥ 99.0%), HCl (37%, ACS reagent), and 1,6-hexanediol were purchased from Sigma Aldrich (Merck). All solutions were prepared in Milli-Q water.

### 4.2. Sample Preparation

All samples were prepared in 10 mM Tris with 100 mM KCl, unless stated otherwise. The pH of the buffer was adjusted with HCl or KOH. Before use, the DNA in buffer at the required pH was heated to 95 °C for 3 min and cooled gradually to room temperature over 2.5 h in a PCR thermocycler (T100, Bio-Rad). Assemblies were prepared by adding PLL to the DNA solution, to final concentrations of 20 µM (C_4_G_2_)_4_ and 1.4 µM PLL. For imaging, 1 µM of FAM- or TAMRA-labeled (C_4_G_2_)_4_ was included in the 20 µM total DNA. For FRET measurements with PLL, 1 µM of the Cy3/BHQ2-labeled strand was included in the same way, and CD measurements with PLL used 20 µM unlabeled (C_4_G_2_)_4_. For the fusion measurements at pH 5 and 9, the concentrations of both components were increased 5-fold (100 µM (C_4_G_2_)_4_, including 1 µM FAM-labeled strand, and 7.1 µM PLL), keeping the DNA:PLL ratio constant. The time-lapse imaging of aggregates at pH 3 was performed at the standard concentrations (20 µM (C_4_G_2_)_4_, including 1 µM TAMRA-labeled strand, and 1.4 µM PLL). The dT22 control was prepared at pH 3 under the same conditions (20 µM dT22, 1.4 µM PLL). For the salt series, samples were prepared in 10 mM Tris (pH 7.4) without added KCl or with 50, 100, 250, 500 or 1000 mM KCl. For the 1,6-hexanediol control, 20 wt% 1,6-hexanediol was included in the buffer (pH 7.4) before PLL was added. The pH of the final samples was checked with a pH meter. Samples were incubated for 15 min after preparation before imaging, and all images were recorded within the following hour.

### 4.3. FRET measurements

Fluorescence measurements were performed on a Fluorolog spectrofluorometer (Horiba) at 25 °C, using a quartz microcuvette (18F-Q-10, Starna). Fluorescence spectra of the FRET construct 5′-Cy3-(C_4_G_2_)_4_-BHQ2-3′ were recorded as a function of pH, with excitation at 532 nm and emission collected from 548 to 800 nm, with excitation and emission slit widths of 2 and 5 nm, respectively. For measurements in the absence of PLL, the FRET construct was used at 1 µM. For measurements with PLL, the labeled strand (1 µM) was included in 20 µM total (C_4_G_2_)_4_ with 1.4 µM PLL. The control strand 5′-Cy3-(G_4_C_2_)_4_ (1 µM, without quencher) was measured under the same conditions. The Cy3 emission intensity at 562 nm was plotted against pH and fitted in OriginPro 2023 to a two-step sigmoidal model (BiDoseResp):

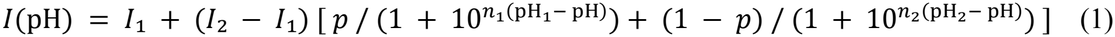

where I_1_ and I_2_ are the intensities at low and high pH, pH_1_ and pH_2_ are the midpoints of the two transitions, n_1_ and n_2_ describe their steepness, and p is the fraction of the total intensity change that occurs in the first transition.

### 4.4. Circular dichroism (CD) measurements

CD spectra were recorded on a JASCO J-1500 spectropolarimeter at 25 °C in a 1 mm path-length quartz cuvette, from 200 to 400 nm, with a scan speed of 500 nm min^−1^ and a bandwidth of 1 nm. Samples contained 20 µM (C_4_G_2_)_4_ without PLL, or 20 µM (C_4_G_2_)_4_ with 1.4 µM PLL. The buffer spectrum was subtracted, and the spectra were smoothed in OriginPro 2023 before analysis. The crossover wavelength was taken as the zero crossing between the main negative and positive DNA bands. CD spectra of PLL alone (1.4 µM) were recorded under the same conditions.

### 4.5. Fluorescence and differential interference contrast (DIC) imaging

Fluorescence and DIC imaging were performed on a Zeiss LSM 880 laser scanning confocal microscope (Axio Observer) with a 63×/1.4 NA oil-immersion objective. Typically, 40 µL of sample was placed on a glass coverslip. FAM-labeled samples were excited at 488 nm, and fluorescence was detected from 493 to 630 nm. TAMRA-labeled samples were excited at 561 nm, and fluorescence was detected from 566 to 680 nm. DIC images were recorded simultaneously. Within each figure, all fluorescence images were recorded with identical laser power and detector gain.

### 4.6. Turbidity measurements

The optical density at 400 nm (OD_400_) of the samples used for imaging was measured on a Synergy H1 multimode microplate reader (BioTek) at room temperature, using 100 µL of sample per well in a 96-well clear flat-bottom plate. The OD_400_ of the buffer alone was subtracted.

### 4.7. Droplet fusion analysis

Fusion events were recorded as fluorescence time-lapse series on a Zeiss LSM 880 (Zeiss) confocal microscope, with frame intervals of 1.3–6.0 s. For each event, the length L of the fusing pair along the fusion axis was measured in each frame using ZEN 3.4 (ZEN lite, Zeiss). The time dependence of L was fitted in OriginPro 2023 (OriginLab) to a compressed exponential:

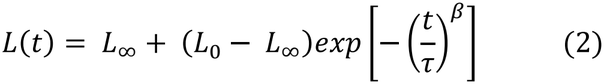

where τ is the fusion time and β is the compression exponent. Time t = 0 was taken as the last frame before L began to decrease. The diameters d_1_ and d_2_ of the two droplets were measured before contact, and the characteristic length was calculated as *l* = (*d*_1_*d*_2_)^1/2^. Complete coalescence was confirmed by comparing the final droplet diameter with (*d*_1_^3^ + *d*_2_^3^)^1/3^. The inverse capillary velocity η/γ was obtained from the slope of a linear fit of τ against *l* with a free intercept.

## 5. Supporting Information

Supplementary Figures S1–S10 are provided as a separate file.

## Acknowledgements

This work was supported by the Professional Development Fund of BITS Pilani. S. Sharma, A. P. Singh and S. Pradhan acknowledge Institute Fellowships from BITS Pilani. S. Sharma also acknowledges the Junior Research Fellowship received from SERB (now ANRF), India, from November 2022 to September 2024 under Project No. SERB/SRG/2022/000341. The authors acknowledge the Sophisticated Instrument Facility (SIF), BITS Pilani, for access to fluorescence confocal and DIC microscopy, and the SATHI Foundation, BITS Pilani, for the CD measurements.

## Notes

### Competing Interest Statement

The authors have declared no competing interest.

