## Supplemental Data 1 for "i-Motif versus Hairpin: The Fold of C9orf72 Antisense Repeat DNA Decides the Material State of Its Assemblies with Poly-L-lysine"

**Corresponding Author**: Satyajit.patra@pilani.bits-pilani.ac.in


### Contents:


1. Cy3 emission of Cy3-labeled $(G_4C_2)_4$ without a quencher as a function of pH **(Figure S1)**

2. CD spectra of $(C_4G_2)_4$ at different pH values in the absence and presence of PLL **(Figure S2)**

3. Fluorescence imaging at pH 4 **(Figure S3)**

4. CD spectra of PLL alone at different pH values **(Figure S4)**

5. Additional fusion events of $(C_4G_2)_4$–PLL droplets at pH 5 **(Figure S5)**

6. Additional fusion events of $(C_4G_2)_4$–PLL droplets at pH 9 **(Figure S6)**

7. Time lapse fluorescence imaging at pH 3 **(Figure S7)**

8. Fluorescence imaging in presence and absence of PLL at pH 3 **(Figure S8)**

9. Effect of salt on droplet formation at pH 7.4 **(Figure S9)**

10. Effect of 1,6-hexanediol (1,6-HD) on droplet formation at pH 7.4 **(Figure S10)**

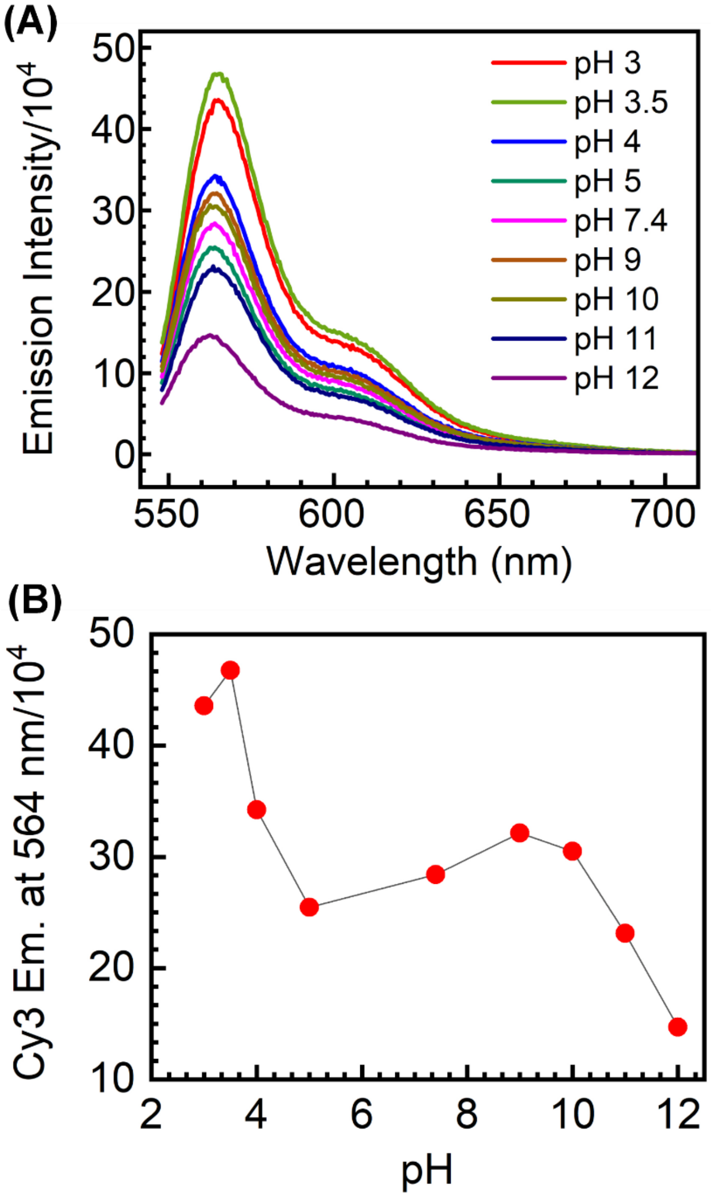



**Figure S1**: **Cy3 emission of Cy3-labeled $(G_4C_2)_4$ without a quencher as a function of pH.** (A) Fluorescence emission spectra of 5′-Cy3-$(G_4C_2)_4$ (1 μM) at different pH values ($\lambda_{ex}$ = 532 nm). (B) Cy3 emission at 564 nm as a function of pH, obtained from the spectra in (A). The emission is highest at pH 3–3.5 and decreases at pH 11–12, opposite to the trend observed for Cy3-$(C_4G_2)_4$-BHQ2 (**Figure 1B**). All measurements were made in 10 mM Tris and 100 mM KCl.

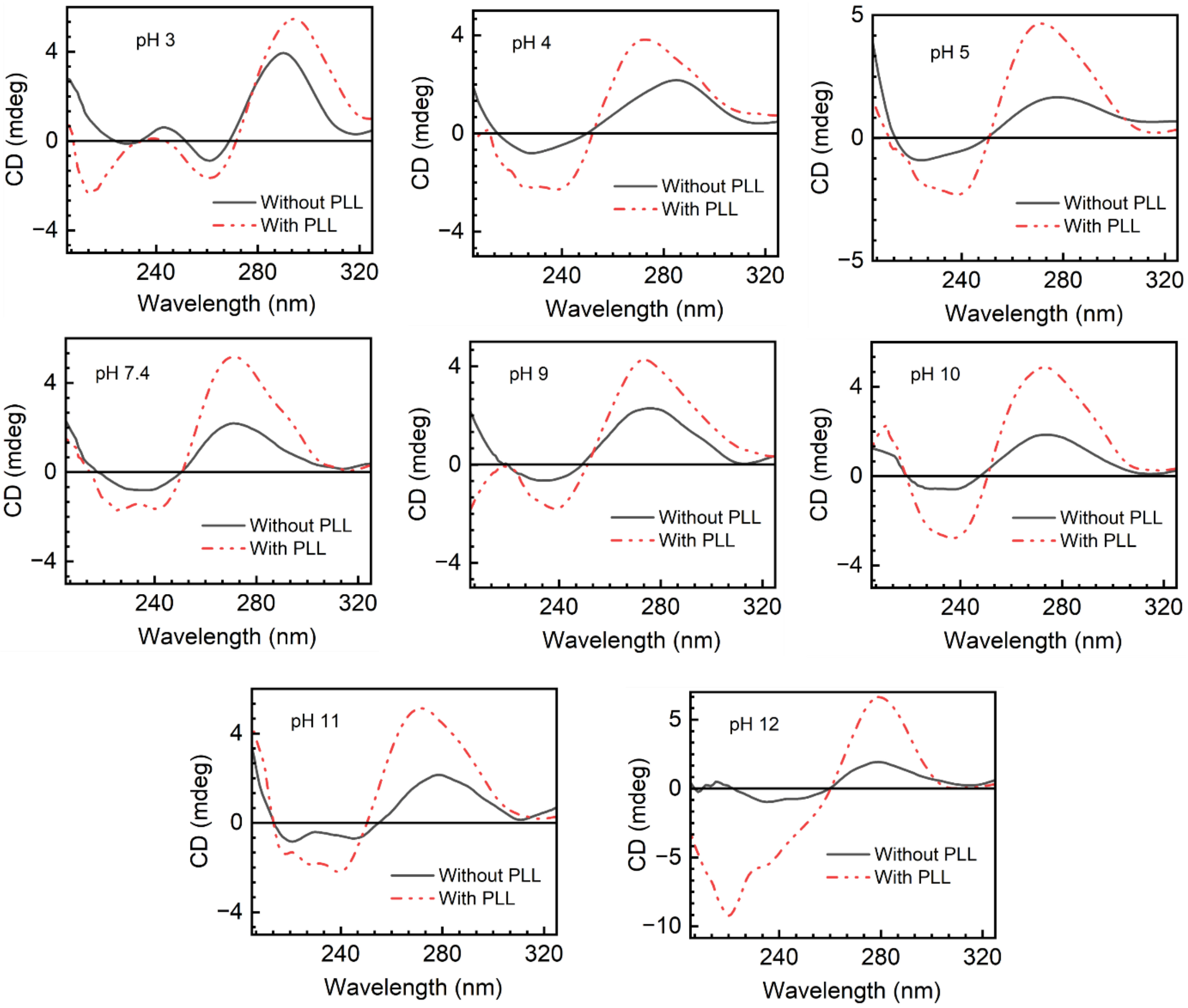



**Figure S2. CD spectra of $(C_4G_2)_4$ at different pH values in the absence and presence of PLL.** CD spectra of 20 μM $(C_4G_2)_4$ without PLL (black solid lines) and with 1.4 μM PLL (red dash-dotted lines) at pH 3–12. The band positions and their changes with pH are similar with and without PLL. The larger amplitude in the presence of PLL likely reflects compaction of the DNA on PLL binding and light scattering by the assemblies. The strong negative band near 220 nm at pH 12 in the presence of PLL arises from α-helical PLL. All samples contained 10 mM Tris and 100 mM KCl.

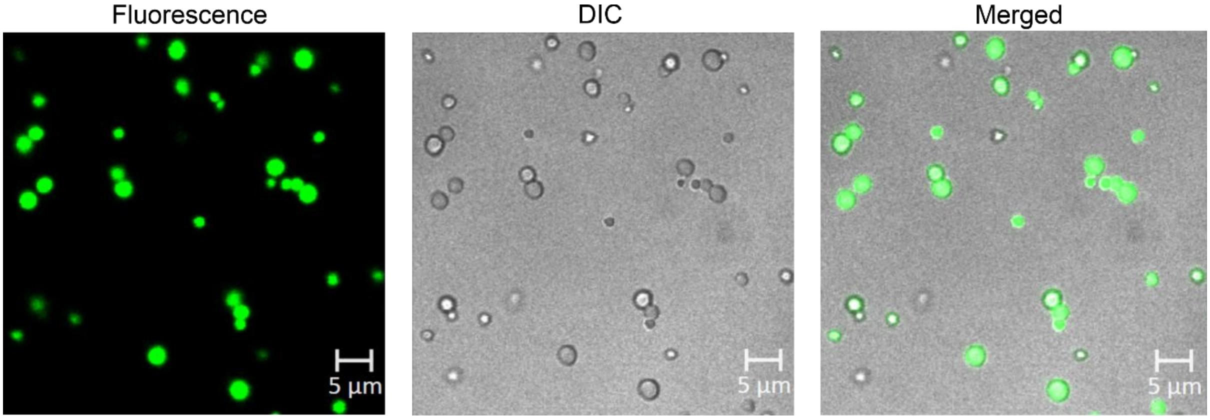


**Figure S3: $(C_4G_2)_4$ forms droplets with PLL at pH 4**. The panels show confocal fluorescence (left), DIC (middle) and merged (right) images of 20 μM $(C_4G_2)_4$, including 1 μM FAM-labeled strand, with 1.4 μM PLL at pH 4.0. Spherical droplets form, as at pH 5–9, whereas irregular aggregates form at pH 3 (**Figure 2A**). The change from aggregates to droplets between pH 3 and 4 coincides with the change from the i-motif to the hairpin-like fold (**Figures 1D** and **4D**). The sample contained 10 mM Tris and 100 mM KCl. Scale bars, 5 μm.

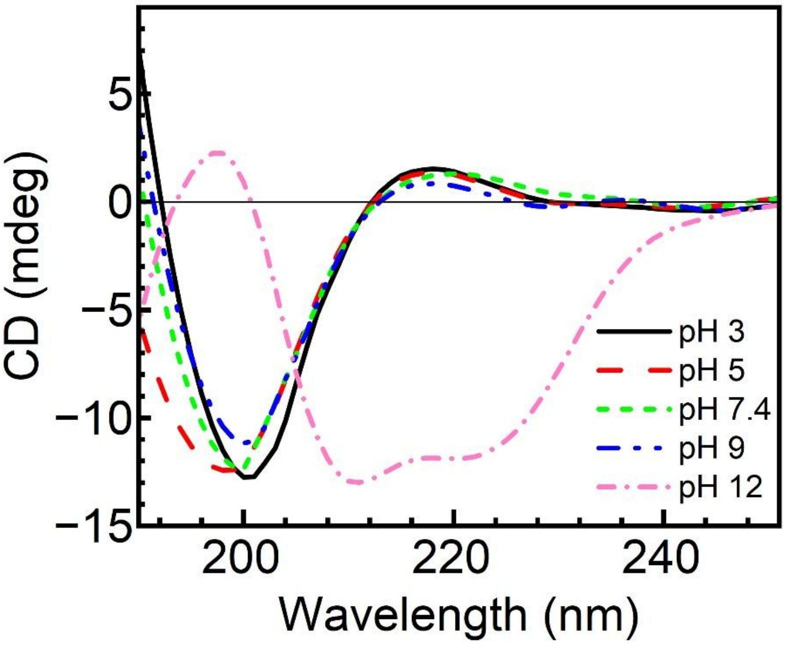


**Figure S4: CD spectra of PLL alone at different pH values**. At pH 3–9, the spectra show a strong negative band near 200 nm and a weak positive band near 218 nm, typical of an unordered (random-coil) chain. At pH 12, the spectrum changes to an α-helical form, with a positive band near 195 nm and two negative bands near 210 and 222 nm. At pH 12 most lysine side chains are deprotonated, which allows helix formation. PLL gives no significant CD signal above about 245 nm, so it does not contribute to the DNA bands analyzed in Figure 4C and Figure S2. PLL concentration, 1.4 μM.

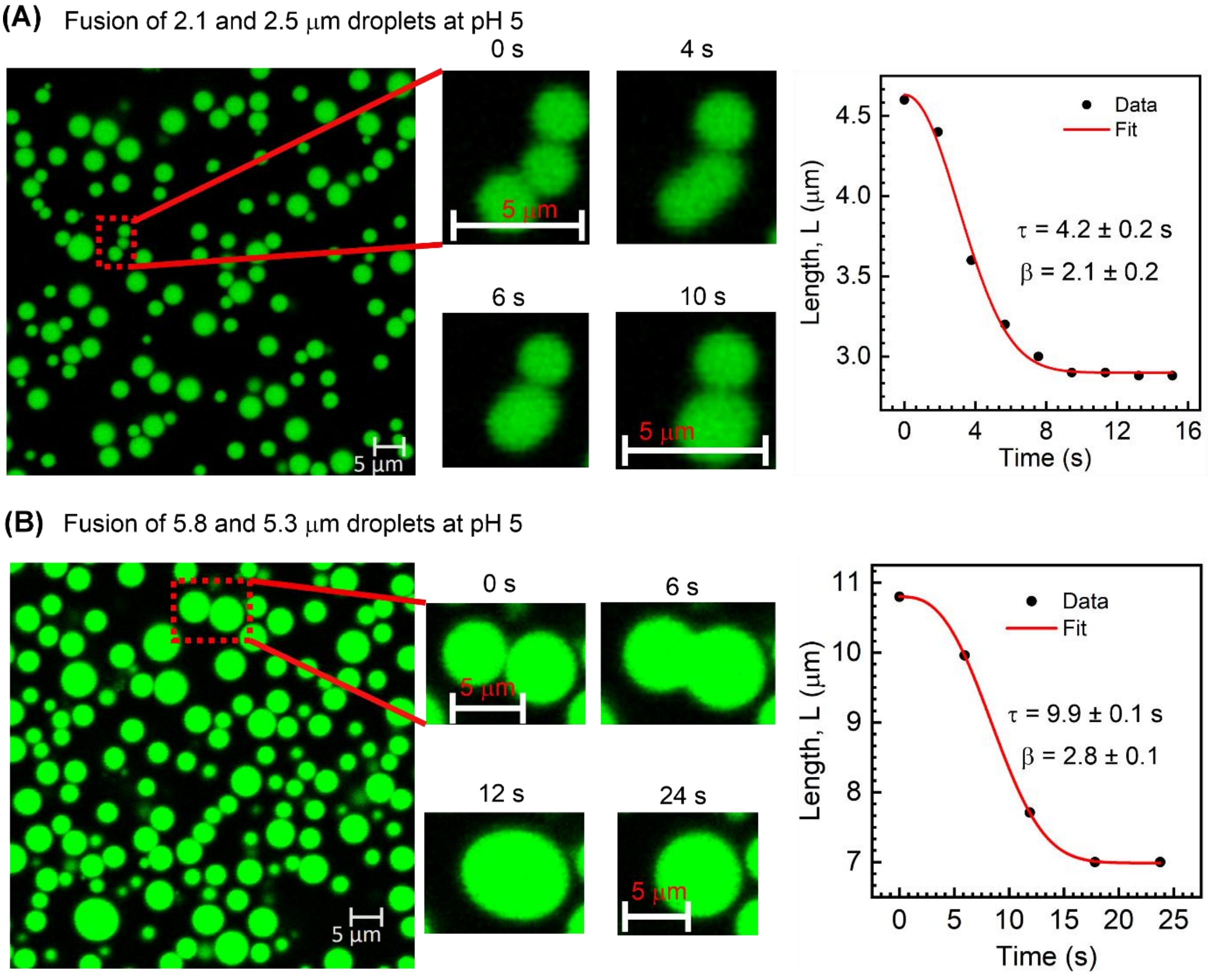



**Figure S5: Additional fusion events of $(C_4G_2)_4$–PLL droplets at pH 5**. (A) Fusion of two droplets with diameters of 2.1 and 2.5 µm. Left: overview image, with the fusing pair marked by the dashed box. Middle: time-lapse images of the fusion event. Right: length of the fusing pair along the fusion axis (L) as a function of time. The solid red line is a fit to $L(t) = L_\infty + (L_0 - L_\infty)exp[-(t/\tau)^\beta]$. (B) The same analysis for two droplets with diameters of 5.8 and 5.3 µm. The frame intervals were 1.9 s in (A) and 6.0 s in (B). Sample conditions are the same as in Figure 3. Both events are included in Figure 3C. Scale bars, 5 µm.

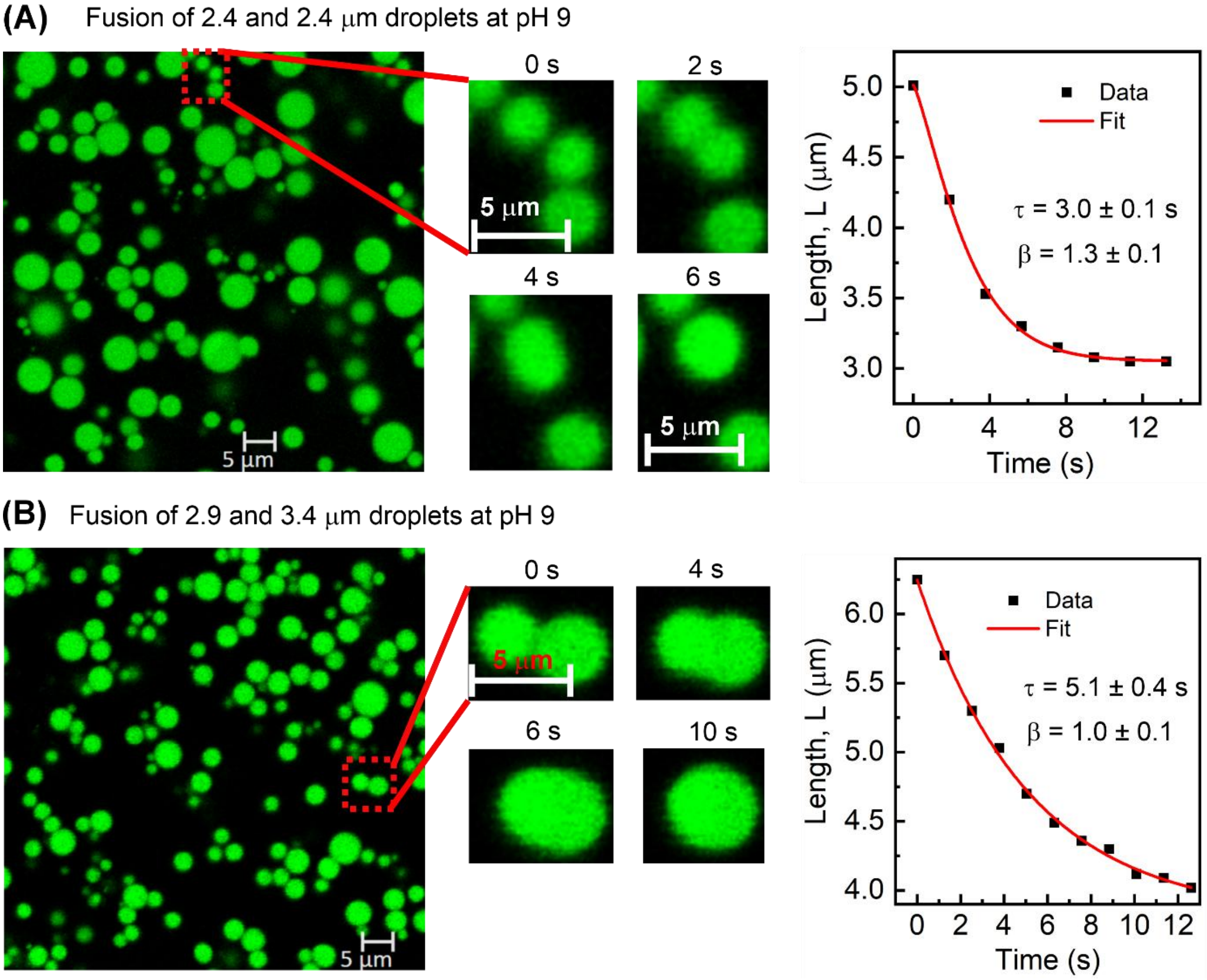



**Figure S6**: **Additional fusion events of $(C_4G_2)_4$–PLL droplets at pH 9.** (A) Fusion of two droplets with diameters of 2.4 µm each. Left: overview image, with the fusing pair marked by the dashed box. Middle: time-lapse images of the fusion event. Right: length of the fusing pair along the fusion axis (L) as a function of time. The solid red line is a fit to $L(t) = L_\infty + (L_0 - L_\infty)\, exp[-(t/\tau)^\beta]$. (B) The same analysis for two droplets with diameters of 2.9 and 3.3 µm. The frame intervals were 1.9 s in (A) and 1.3 s in (B). Sample conditions are the same as in Figure 3. Both events are included in Figure 3D. Scale bars, 5 µm.

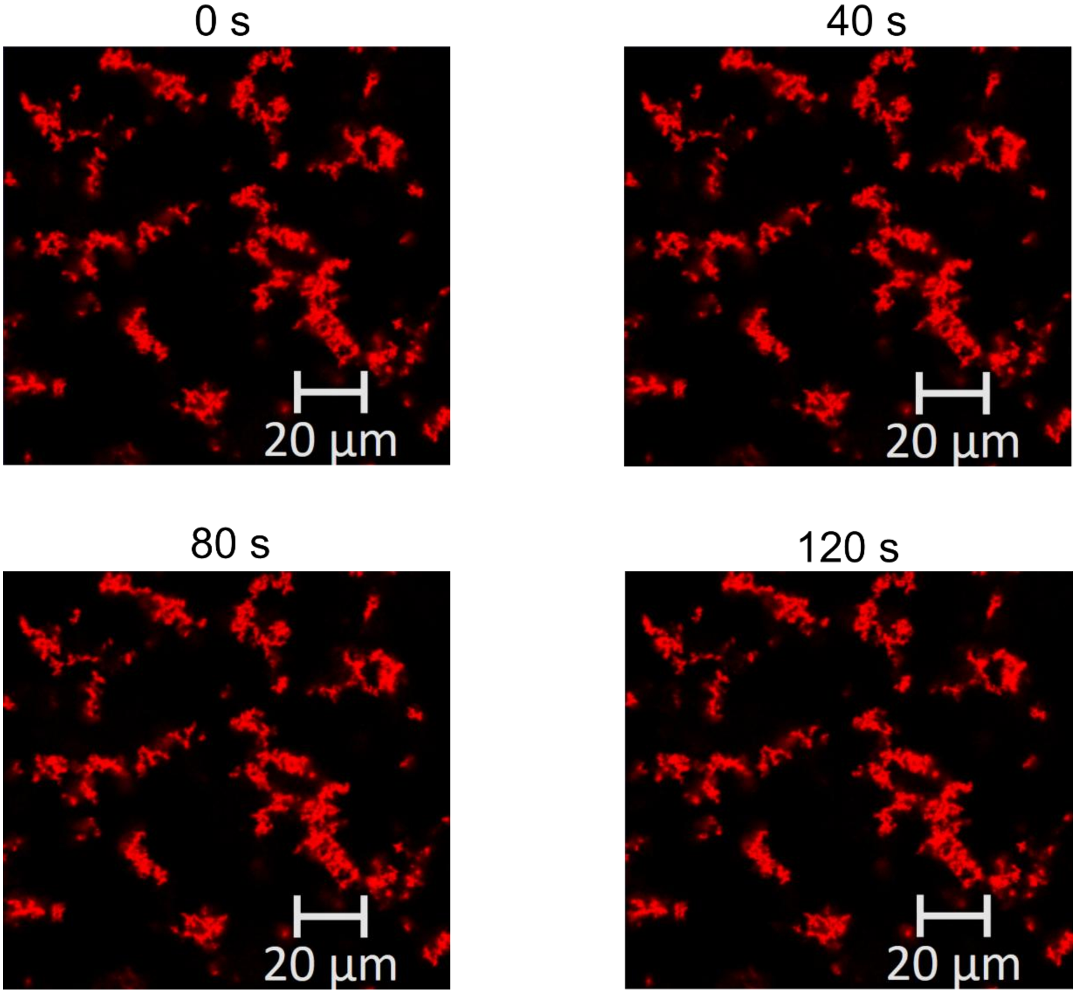


**Figure S7**: **The aggregates formed by $(C_4G_2)_4$ and PLL at pH 3 do not fuse**. The panels show confocal fluorescence images of the same field at 0, 40, 80 and 120 s. Over this time, the aggregates keep their irregular shape and do not coalesce. The sample contained 20 μM $(C_4G_2)_4$, including 1 μM TAMRA-labeled strand, and 1.4 μM PLL at pH 3. Scale bars, 20 μm.

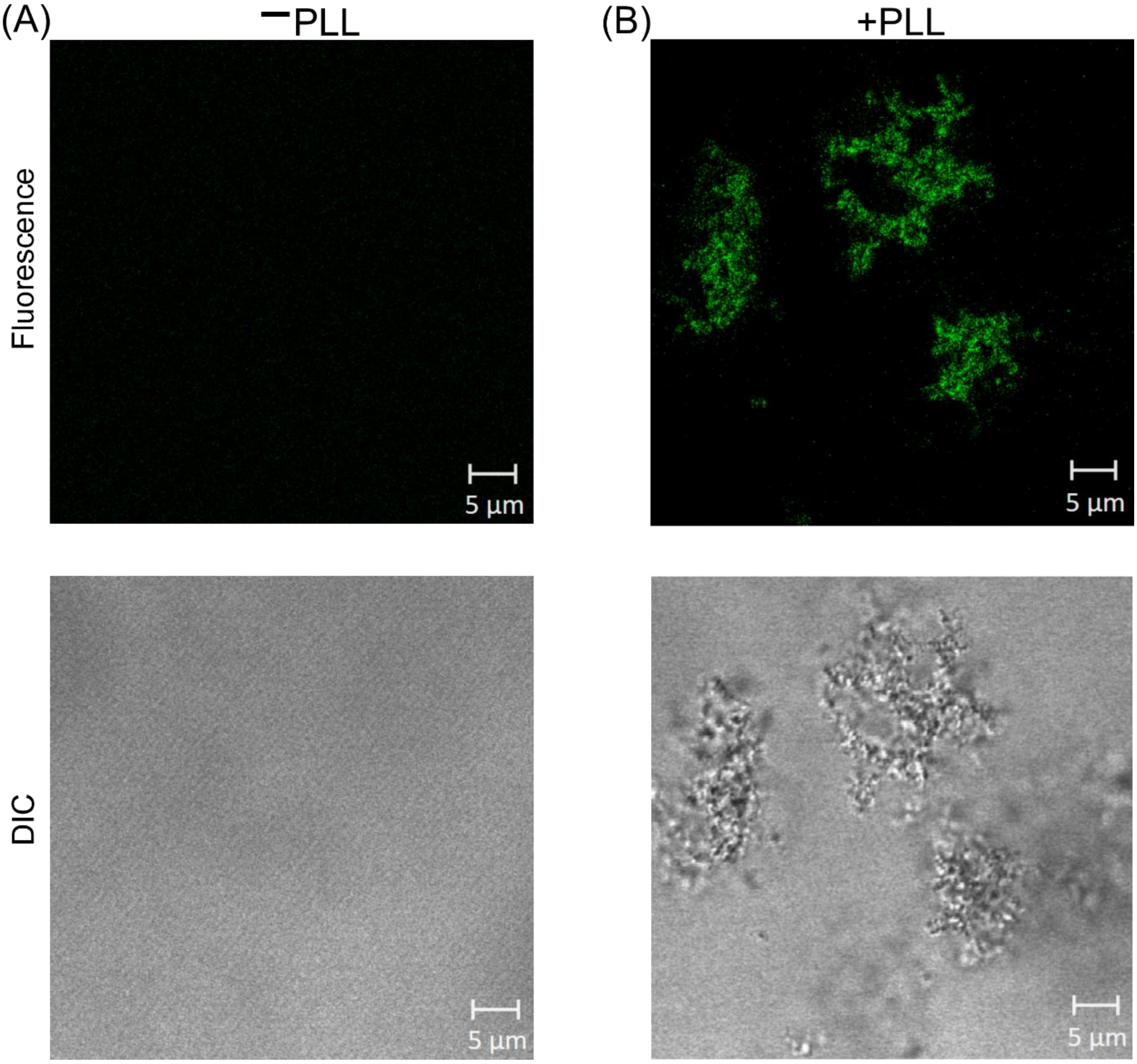



**Figure S8: PLL is required for assembly at pH 3.** $(C_4G_2)_4$ at pH 3 (A) without and (B) with PLL. Top, FAM fluorescence; bottom, DIC. No assemblies form without PLL, whereas irregular aggregates form with PLL. Samples contained 20 μM $(C_4G_2)_4$ (including 1 μM FAM-labeled strand) in 10 mM Tris with 100 mM KCl, with 1.4 μM PLL in (B), and were imaged 15-75 min after preparation under identical imaging settings. Scale bars, 5 μm.

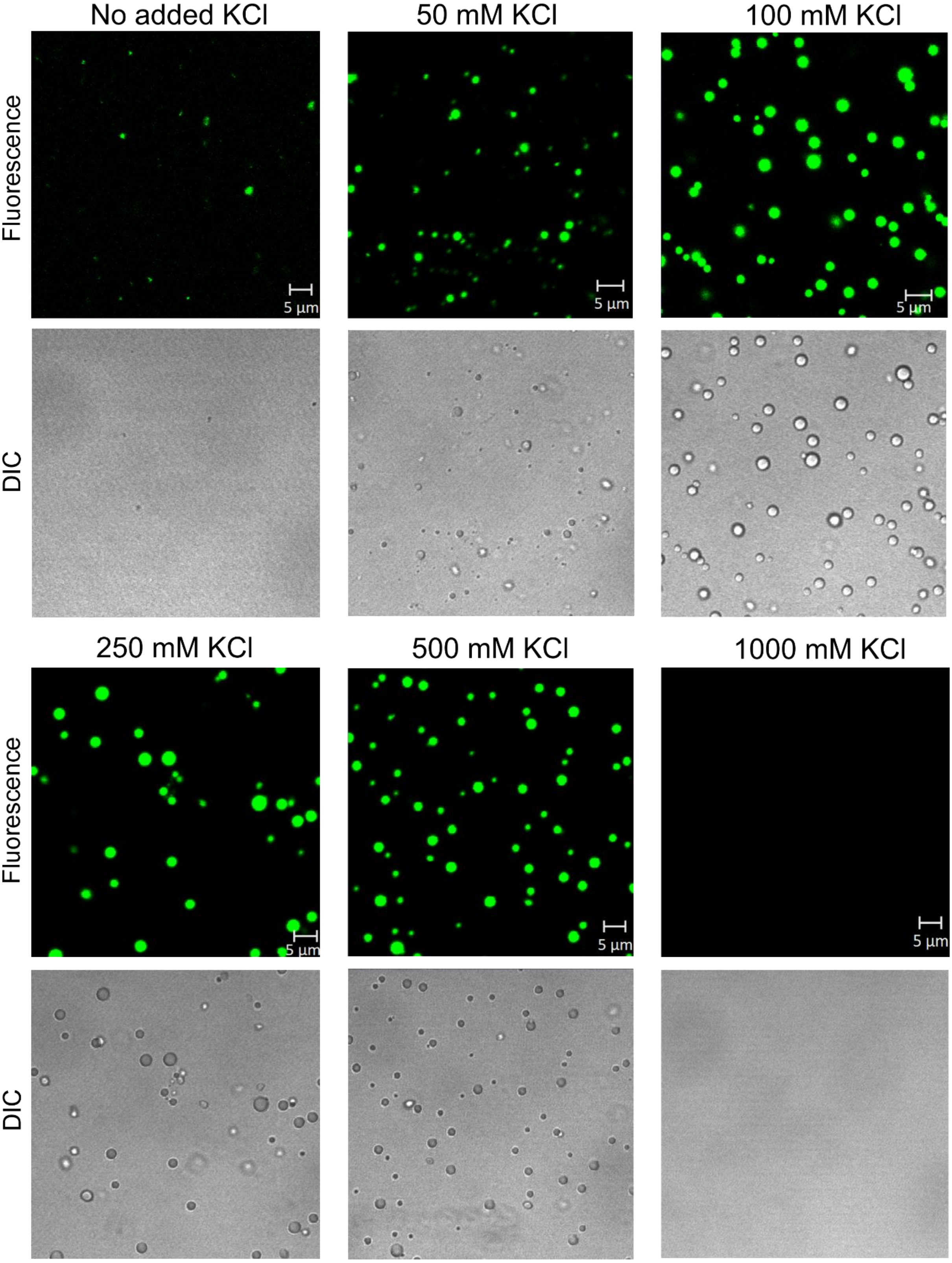


**Figure S9: Effect of salt on droplet formation at pH 7.4.** $(C_4G_2)_4$ with PLL prepared without added KCl and in 50, 100, 250, 500 and 1000 mM KCl. For each condition, FAM fluorescence (top) and DIC (bottom) images are shown. Without added KCl, only a few small droplets form. Round droplets form between 50 and 500 mM KCl, and no assemblies form in 1000 mM KCl. Samples contained 20 µM $(C_4G_2)_4$ (including 1 µM FAM-labeled strand) and 1.4 µM PLL in 10 mM Tris and were imaged 15-75 min after preparation. Scale bars, 5 µm.

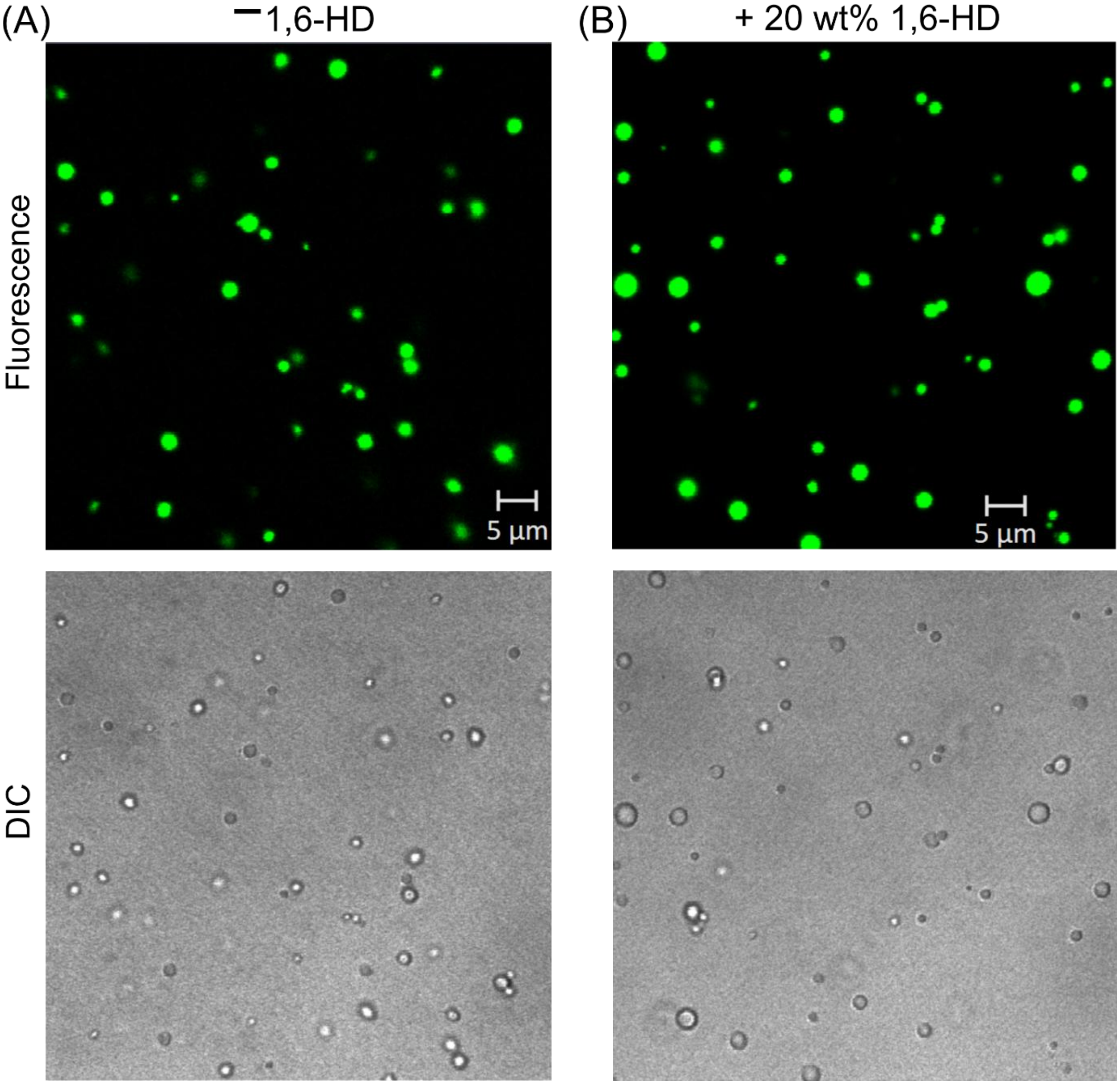


**Figure S10**: **Effect of 1,6-hexanediol (1,6-HD) on droplet formation at pH 7.4.** $(C_4G_2)_4$ with PLL prepared (A) without and (B) with 20 wt% 1,6-HD. FAM fluorescence (top) and DIC (bottom) images are shown; DIC images are at the same scale as the fluorescence images above them. Droplets form in both cases. Samples contained 20 µM $(C_4G_2)_4$ (including 1 µM FAM-labeled strand) and 1.4 µM PLL in 10 mM Tris with 100 mM KCl and were imaged 15-75 min after preparation. Scale bars, 5 µm.
